# SubPlots: A Visualization Toolbox for FreeSurfer Subregional Segmentations of the Amygdala, Hippocampus, and Thalamus

**DOI:** 10.64898/2026.12.15.774116

**Authors:** Alice Ballerini, Tudor Sintu, Sara Larivière, Anna Elisabetta Vaudano

## Abstract

Automated subregional segmentation of the amygdala, hippocampus, and thalamus is widely used in structural neuroimaging, especially thanks to the available dedicated FreeSurfer modules. However, visualizing the resulting subregional measures in an anatomical and reproducible format remains challenging. Subregional findings are often reported in tables or generic statistical plots, which can make their anatomical distribution difficult to appreciate. When anatomical figures are required, researchers may resort to manually drawn schematics or ad hoc visualization code, making figure generation time-consuming and difficult to standardize. Existing programmatic tools mainly target cortical representation or whole subcortical structures, while recent approaches provide alternative parcellation- or surface-based visualizations that do not directly correspond to the subregional outputs of FreeSurfer. Here, we introduce SubPlots, a lightweight, open-source Python toolbox for visualizing region-wise data on standardized two-dimensional templates of amygdala nuclei, hippocampal subfields, and thalamic nuclei. From a simple CSV input, SubPlots generates bilateral figures using a common rendering framework and consistent visual conventions across structures, without requiring neuroimaging-specific software or manual figure construction. We demonstrate the applicability of the toolbox using previously published subregional volumetric findings from temporal lobe epilepsy, and describe a template construction procedure that could support future extensions to additional anatomical structures. SubPlots provides a reproducible and flexible approach for communicating subregional neuroimaging findings while preserving their anatomical organization.

## 1. Introduction

The limbic system comprises interconnected cortical and subcortical grey matter structures that link visceral states and emotion with cognition and behavior.^1^ Among its principal components, the hippocampus and amygdala lie within the medial temporal lobe, whereas thalamic nuclei contribute to hippocampal-cortical and amygdala-prefrontal circuitry through anatomically distributed pathways.^2^ These structures therefore operate as interconnected nodes within a broader network rather than as isolated entities, and alterations affecting one component may be coupled with changes in others.

Quantitative morphometry has become a mainstay of structural neuroimaging, with FreeSurfer^3^ among the most widely adopted platforms for automated whole-brain segmentation and cortical parcellation from conventional 3D T1-weighted MRI. In addition to its standard subcortical segmentation framework, FreeSurfer provides dedicated subregional segmentation modules for the amygdala, hippocampus, and thalamus. These approaches were developed from high-resolution ex vivo MRI and histological data and adapted to in vivo imaging using Bayesian inference.^4–6^ Importantly, despite their high-resolution atlas foundation, the corresponding FreeSurfer pipelines can be applied to conventional whole-brain 3D T1-weighted scans, including standard 3T acquisitions. Thus, ultra-high-field imaging, such as 7T, is not strictly required. The increased anatomical granularity is important because these structures are intrinsically heterogeneous. The amygdala can be subdivided into nine nuclei with distinct connectivity and functional profiles,^4^ the hippocampus comprises subfields that differ in cytoarchitecture and involvement across pathological conditions,^5^ and the thalamus contains multiple nuclei with distinct cortical projection patterns.^6^ This heterogeneity also matters for interpreting structural alterations. From a clinical perspective, these subcortical structures are not uniformly affected across neurological disorders. In temporal lobe epilepsy (TLE), for example, alterations have been described in the amygdala, hippocampus, and thalamus, with individual subregions showing different patterns of involvement.^7–9^ Moreover, Alzheimer’s disease studies have shown differential vulnerability across hippocampal subfields,^10,11^ while other neurodegenerative disorders such as frontotemporal dementia have been associated with selective alterations of specific thalamic nuclei.^12^ These findings highlight why treating the amygdala, hippocampus, and thalamus as a single entity can obscure clinically relevant patterns of regional involvement. Since subregional morphometry becomes increasingly accessible, it can therefore provide a more detailed characterization of disease-related alterations. However, extracting this information is only one part of the research process: subregional results must also be communicated in a form that preserves their anatomical organization. Thus, the increased anatomical resolution also creates a need for visualization methods that can communicate these patterns clearly and in their anatomical context. Anatomical figures can convey spatial patterns that are difficult to capture using bar plots or tables alone. Nevertheless, as highlighted by Chopra and colleagues,^13^ neuroimaging figures are still often generated through manual manipulation of graphical interfaces, followed by screenshot export and subsequent editing. Such workflows are difficult to standardize and reproduce, and may make it challenging to regenerate an identical figure even for the original analyst.^13^

Code-based approaches have addressed this reproducibility gap at the cortical and whole-subcortical levels. The R package ggseg, for example, enables region-wise values to be mapped onto Desikan-Killiany cortical and aseg subcortical geometries within the ggplot2 ecosystem.^14^ The ENIGMA Toolbox provides out-of-the-box Python and MATLAB functions for surface- and parcellation-based visualization within a broader multisite neuroimaging framework.^15^ More recently, subcortex_visualization has expanded the range of non-cortical visualization tools by providing vectorized two-dimensional representations of twelve subcortical and cerebellar parcellations, including two thalamic atlases.^16^ Other packages, such as fsbrain^17^ and BrainPainter,^18^ generate three-dimensional representations by mapping regional values directly onto anatomical meshes from tabular input. At the subregional level, HippoMaps^19^ provides visualizations of hippocampal subfields using folded and unfolded hippocampal surfaces derived from the HippUnfold framework.^20^

Despite these advances, a specific gap remains for users of the FreeSurfer subregional pipelines (**Table 1**). Existing tools either represent the amygdala and hippocampus as undivided structures or use subregional definitions that differ from those implemented by FreeSurfer. Similarly, although thalamic visualization tools are available, their parcellations differ from the FreeSurfer thalamic segmentation in terms of nuclear boundaries and/or the number of regions represented.^16^ Consequently, researchers who generate subregional measures using the FreeSurfer amygdala, hippocampal, or thalamic modules lack a directly corresponding, unified visualization workflow.

**Table 1.**
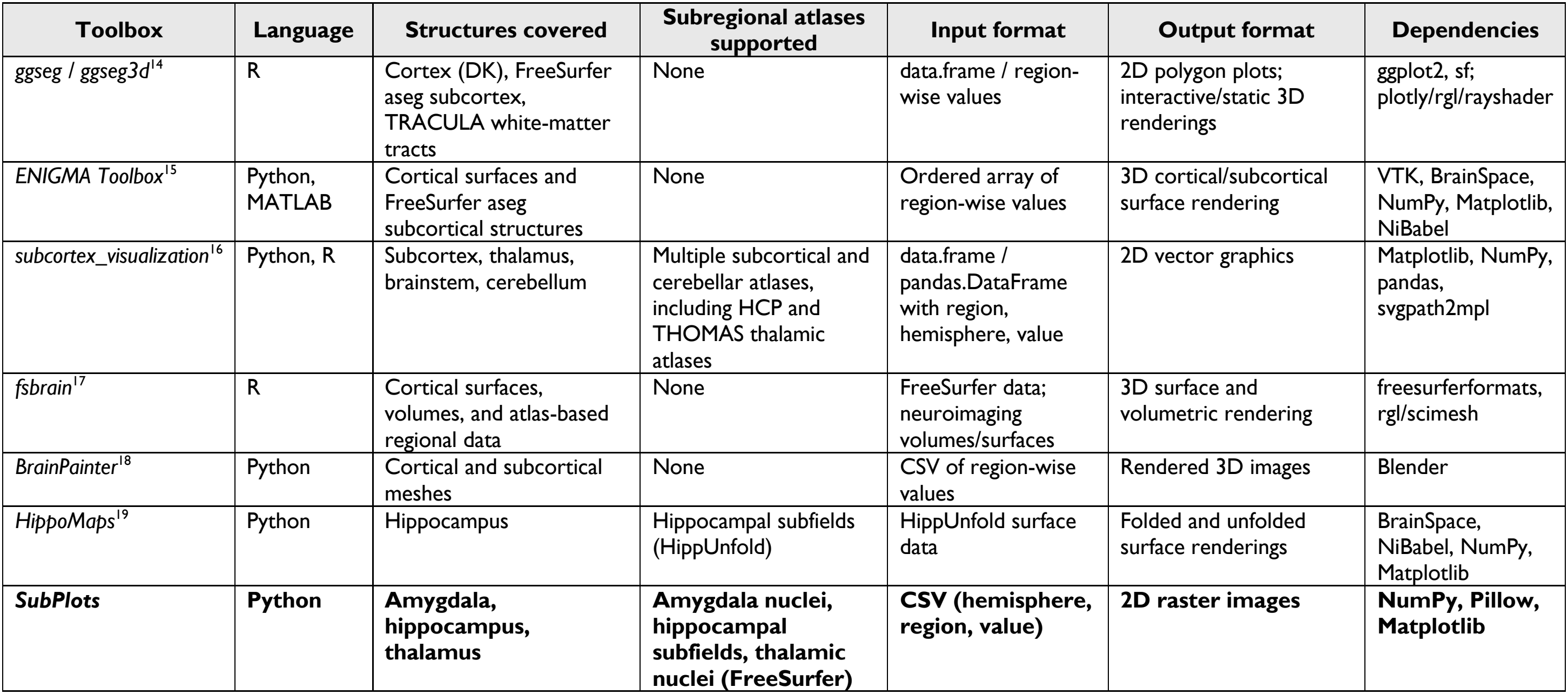
Code-based tools for visualization of region-wise neuroimaging data with subcortical coverage. The table summarizes the language, anatomical coverage, supported subregional parcellations, input and output formats, and key dependencies of selected visualization tools. The comparison is restricted to code-based packages that directly generate anatomical visualizations from user-provided data; general-purpose neuroimaging viewers are not included. Information reflects the versions and documentation available at the time of writing.

| **Toolbox** | **Language** | **Structures covered** | **Subregional atlases supported** | **Input format** | **Output format** | **Dependencies** |
|---|---|---|---|---|---|---|
| *ggseg* / *ggseg3d*<sup>14</sup> | R | Cortex (DK), FreeSurfer aseg subcortex, TRACULA white-matter tracts | None | data.frame / region-wise values | 2D polygon plots; interactive/static 3D renderings | ggplot2, sf; plotly/rgl/rayshader |
| *ENIGMA Toolbox*<sup>15</sup> | Python, MATLAB | Cortical surfaces and FreeSurfer aseg subcortical structures | None | Ordered array of region-wise values | 3D cortical/subcortical surface rendering | VTK, BrainSpace, NumPy, Matplotlib, NiBabel |
| *subcortex_visualization*<sup>16</sup> | Python, R | Subcortex, thalamus, brainstem, cerebellum | Multiple subcortical and cerebellar atlases, including HCP and THOMAS thalamic atlases | data.frame / pandas.DataFrame with region, hemisphere, value | 2D vector graphics | Matplotlib, NumPy, pandas, svgpath2mpl |
| *fsbrain*<sup>17</sup> | R | Cortical surfaces, volumes, and atlas-based regional data | None | FreeSurfer data; neuroimaging volumes/surfaces | 3D surface and volumetric rendering | freesurferformats, rgl/scimesh |
| *BrainPainter*<sup>18</sup> | Python | Cortical and subcortical meshes | None | CSV of region-wise values | Rendered 3D images | Blender |
| *HippoMaps*<sup>19</sup> | Python | Hippocampus | Hippocampal subfields (HippUnfold) | HippUnfold surface data | Folded and unfolded surface renderings | BrainSpace, NiBabel, NumPy, Matplotlib |
| ***SubPlots*** | **Python** | **Amygdala, hippocampus, thalamus** | **Amygdala nuclei, hippocampal subfields, thalamic nuclei (FreeSurfer)** | **CSV (hemisphere, region, value)** | **2D raster images** | **NumPy, Pillow, Matplotlib** |

Here, we present SubPlots, a lightweight open-source Python toolbox designed to bridge this gap. SubPlots maps user-provided scalar values onto standardized two-dimensional schematic representations of amygdala, hippocampal, and thalamic subregions, generating bilateral figures with consistent visual conventions. The toolbox provides consistent rendering conventions across structures while allowing users to customize visualization parameters through a scriptable command-line interface. In the present work, we describe the design and implementation of SubPlots and its anatomical templates, and further demonstrate its application to previously published subregional volumetric data from patients with TLE.

## 2. SubPlots toolbox

### 2.1 Installation and troubleshooting

SubPlots is open-source software distributed under the BSD 3-Clause License. The repository is primarily maintained by the first author, with contributions from the co-authors, who are responsible for reviewing reported issues and proposed contributions. Users are encouraged to report issues, ask questions, and suggest improvements through the project’s GitHub repository, and contributions are welcomed through pull requests. SubPlots requires Python 3.9 or later and is installed by cloning the GitHub repository and installing the package from the local source directory:

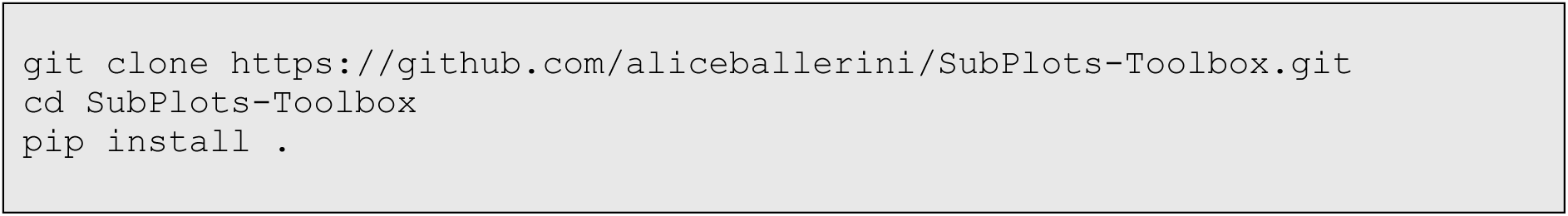

Users who wish to modify the source code can install the package in editable mode (`pip install -e .`), so that changes take effect without reinstallation. Installation within a dedicated virtual environment is recommended.

No neuroimaging-specific software, external system libraries, or compilation steps are required for installation. For troubleshooting, users can consult the documentation, example files, and the video tutorial distributed with the package or report installation and execution issues through the GitHub repository.

### 2.2. Software implementation and package dependencies

SubPlots is implemented in Python3 and relies on three libraries: (i) NumPy^21^ for numerical array operations, (ii) Pillow^22^ for polygon rasterization, image manipulation, and compositing, and (iii) Matplotlib^23^ for colormap and colorbar rendering. The toolbox does not require neuroimaging libraries, machine-learning or deep-learning frameworks, or GPU acceleration. The rendering pipeline is designed to operate entirely on standard CPU-based hardware, making it accessible to users without specialized computing resources. Bilateral figures are generated at a default output resolution of 2200 pixels, using a supersampling step to improve the quality of polygon boundaries and subsequent image downsampling.

Computational performance was assessed on a 2020 MacBook Pro (Apple M1, 8 GB RAM; macOS 12.7.6; Python 3.13.4; NumPy 2.5.3; Pillow 12.3.0; Matplotlib 3.11.2). Under the default rendering configuration, mean execution times for bilateral figures were 10.8 (± 0.6) seconds for the amygdala, 10.0 (± 0.3) seconds for the hippocampus, and 12.5 (± 0.3) seconds for the thalamus. The current version of SubPlots has been tested on Python 3 across macOS (Apple M3 Max 36 GB), Linux, and Windows environments (HP Z2 G9 Tower, Intel Core i9-14900K CPU, 64 GB RAM).

### 2.3. Anatomical templates

Six anatomical templates are distributed with the package as NumPy archives, with one template provided for each hemisphere of the amygdala (amy), hippocampus (hippo), and thalamus (thal). Each archive contains the outer boundary of the target structure together with a closed polygon defining each subregion, represented as vertex coordinates in a normalized unit space. This representation separates the anatomical template from the final image resolution and allows the same template to be rendered at different output sizes. The templates use the naming conventions of the corresponding FreeSurfer segmentation modules (**Table 2**), allowing region names in the user-provided input file to be directly matched to the labels generated by the segmentation pipelines (**Figure 1**). The set of regions represented by each template was defined based on the labels returned by the corresponding FreeSurfer module (**Table 3**). For the hippocampus and thalamus, the correspondence between the nuclei considered in the underlying segmentation and their representation in SubPlots is detailed in the **Supplementary Materials**.

**Table 2.** Structures supported by SubPlots, with their source atlas, number of rendered regions, and command-line entry point.

| **Structure** | **Source atlas** | **Rendered regions** | **Entry point** |
|---|---|---|---|
| Amygdala | Saygin et al. (2017) | 9 nuclei | amy-plot |
| Hippocampus | Iglesias et al. (2015) | 9 subregions | hippo-plot |
| Thalamus | Iglesias et al. (2018) | 14 nuclei | thal-plot |

**Table 3.**
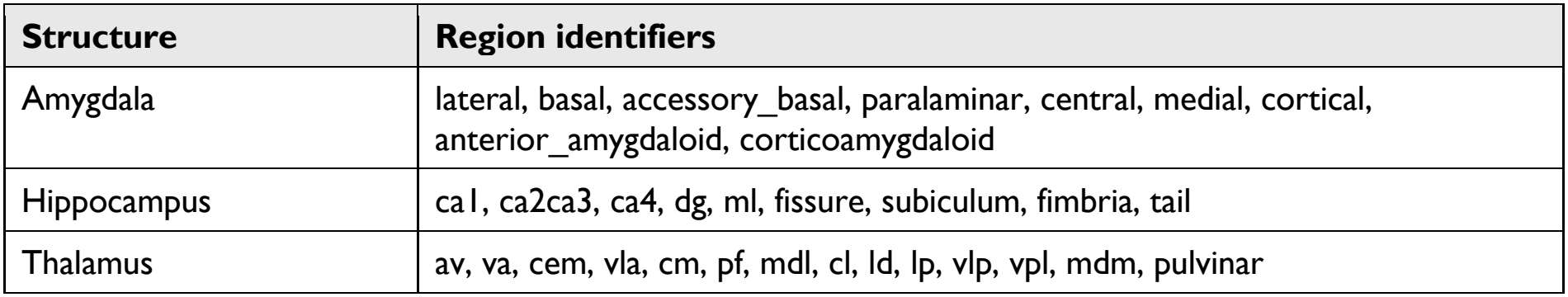
Region identifiers accepted by the SubPlots entry points. Names are matched case-insensitively and tolerate hyphen, underscore, and whitespace variants.

| **Structure** | **Region identifiers** |
|---|---|
| Amygdala | lateral, basal, accessory_basal, paralaminar, central, medial, cortical, anterior_amygdaloid, corticoamygdaloid |
| Hippocampus | ca1, ca2ca3, ca4, dg, ml, fissure, subiculum, fimbria, tail |
| Thalamus | av, va, cem, vla, cm, pf, mdl, cl, ld, lp, vlp, vpl, mdm, pulvinar |

**Figure 1.**
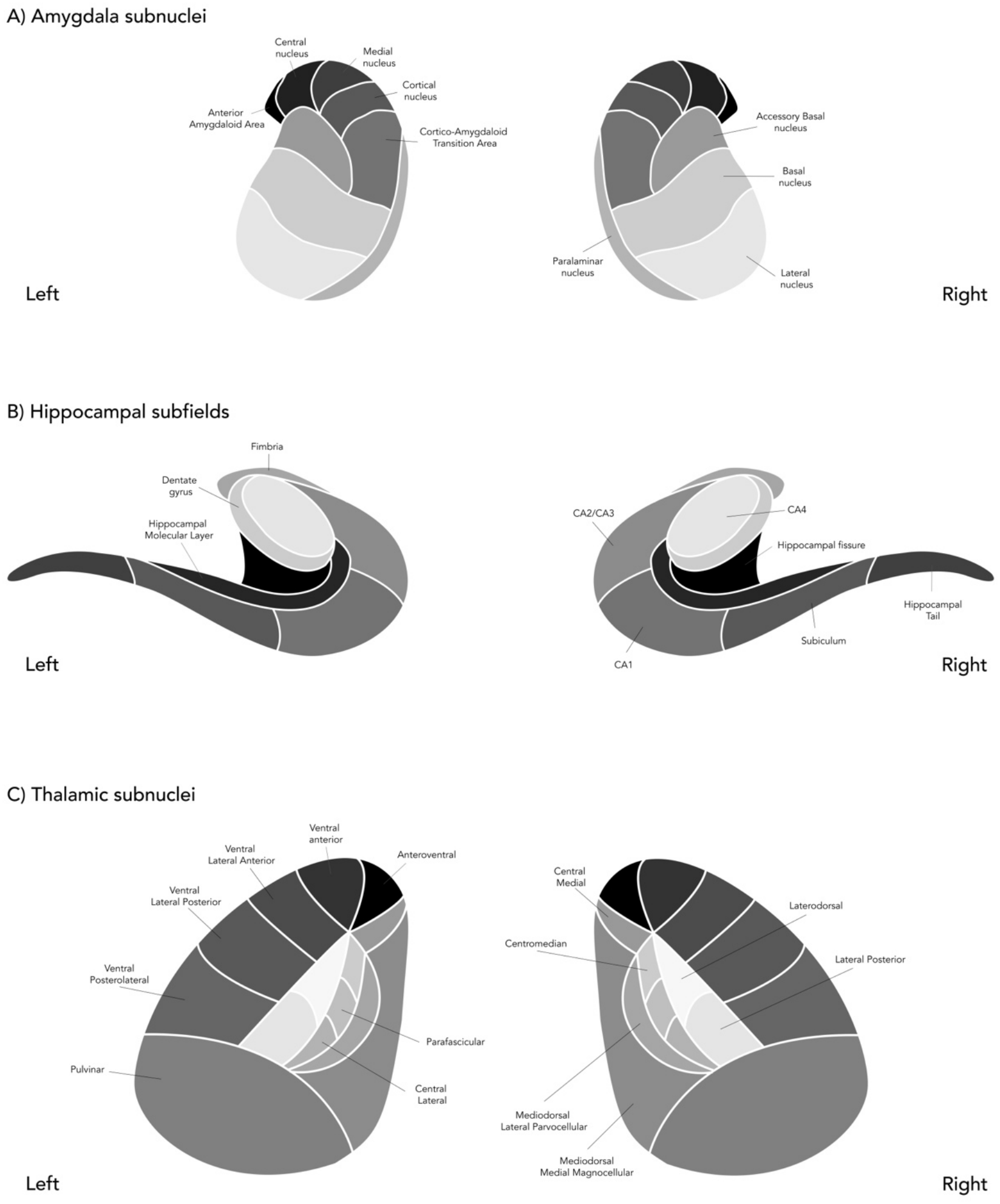
The anatomical templates distributed with SubPlots. Each structure is represented by a pair of mirrored templates, one per hemisphere, as left and right. The constituent regions are labelled for each subcortical structure. (A) The amygdala, parcellated into nine nuclei; (B) the hippocampus, parcellated into nine subregions; (C) the thalamus, parcellated into fourteen nuclei. The templates are anatomical schematics; they preserve the topological arrangement of the regions and their relative proportions, whereas distances within a rendered figure should not be interpreted metrically. The identifiers accepted in the CSV input file are listed in Table 3.

When the FreeSurfer segmentation does not distinguish neighboring anatomical regions as separate labels, these regions are represented as a single merged region in SubPlots. For the hippocampal template, CA2 and CA3 are not independently segmented by the FreeSurfer hippocampal subfield module^5^ and are therefore represented as a single ca2ca3 region. Together with the remaining FreeSurfer labels, this results in nine rendered hippocampal regions rather than ten. For the thalamic template, several nuclei returned by the segmentation are not included as separate regions in SubPlots, whereas the four pulvinar subdivisions are represented collectively as a single pulvinar region. **Supplementary Tables 1** and **2** provide the complete mapping of FreeSurfer hippocampal subregions and thalamic nuclei, respectively, to the regions represented in SubPlots. This grouping reduces the number of displayed labels while preserving their correspondence with the broader anatomical organization.

Two regions included in the hippocampal template (i.e., the hippocampal fissure and molecular layer) are not proper hippocampal subfields in the strict cytoarchitectonic sense^5,24^. They are nevertheless retained as separate regions because they are returned as distinct labels by the FreeSurfer segmentation and are therefore included in the volumetric output of the corresponding pipeline.

### 2.4. From FreeSurfer output to SubPlots input

Users who have run the FreeSurfer subregional segmentation pipelines can use the volumetric outputs generated for each participant as input for the SubPlots conversion scripts. These outputs contain region-wise volume estimates associated with the original FreeSurfer label names and are provided separately for the left and right hemispheres. To facilitate their conversion into the CSV format required by SubPlots, the toolbox includes three Python scripts, one for each supported structure: `amy_volumes_to_csv.py`, `hippo_volumes_to_csv.py`, and `thal_volumes_to_csv.py`. Each script reads the corresponding left- and right-hemisphere volume files, maps the original FreeSurfer labels to the region identifiers used by SubPlots, and generates a bilateral CSV file containing three columns: hemi, region, and value. Volumes-to-csv scripts accept both the standard FreeSurfer statistics files (e.g., `amygdalar-nuclei.lh.T1.v22.stats` and `amygdalar-nuclei.rh.T1.v22.stats`) and the two-column text format output from segment_subregions available for FreeSurfer 7.3+ (e.g., `lh.amygNucVolumes.txt` and `rh.amygNucVolumes.txt`).

The conversion procedure differs across structures according to the correspondence between the original segmentation labels and the regions represented in SubPlots. For the amygdala, the nine FreeSurfer labels are directly mapped to the corresponding SubPlots region identifiers, preserving their individual volumetric values. For the hippocampus and thalamus, multiple FreeSurfer labels may contribute to a single SubPlots region. In these cases, the script sums the corresponding volumes separately for each hemisphere before assigning the resulting value to the target region. The complete label-to-region mappings for hippocampus and thalamus are provided in the **Supplementary Tables 1** and **2**.

Users can also bypass the conversion scripts and directly provide their own CSV files containing any region-wise scalar measures supported by SubPlots, as described in Section 2.5.

### 2.5 Working with your data

SubPlots can accommodate a broad range of region-wise scalar measures, irrespective of their source or analytical context. Examples include raw or normalized volumes, group differences, effect sizes, t- or z-statistics, p-values, correlation coefficients, and asymmetry indices. The input CSV file can be provided in one of two formats. For hemisphere-specific values, the file should contain three columns: hemi, region, and value. When the same value is to be applied to both hemispheres, the hemi column can be omitted, leaving only region and value. Region names are normalized during input parsing, allowing differences in capitalization, whitespace, and the use of spaces or hyphens to be accommodated. Hemisphere labels are also normalized case-insensitively: “lh”, “left”, and “l” are interpreted as the left hemisphere, whereas “rh”, “right”, and “r” are interpreted as the right hemisphere. Example input files for each supported structure are provided in the **Supplementary Tables 3, 4** and **5**.

### 2.6. Colormap selection and value-range normalization

Each supported structure is accessed through a dedicated command-line entry point: `amy-plot`, `hippo-plot`, and `thal-plot`. The three commands share the same argument interface and differ only in the anatomical template loaded by the renderer. A minimal example using the light preset is:

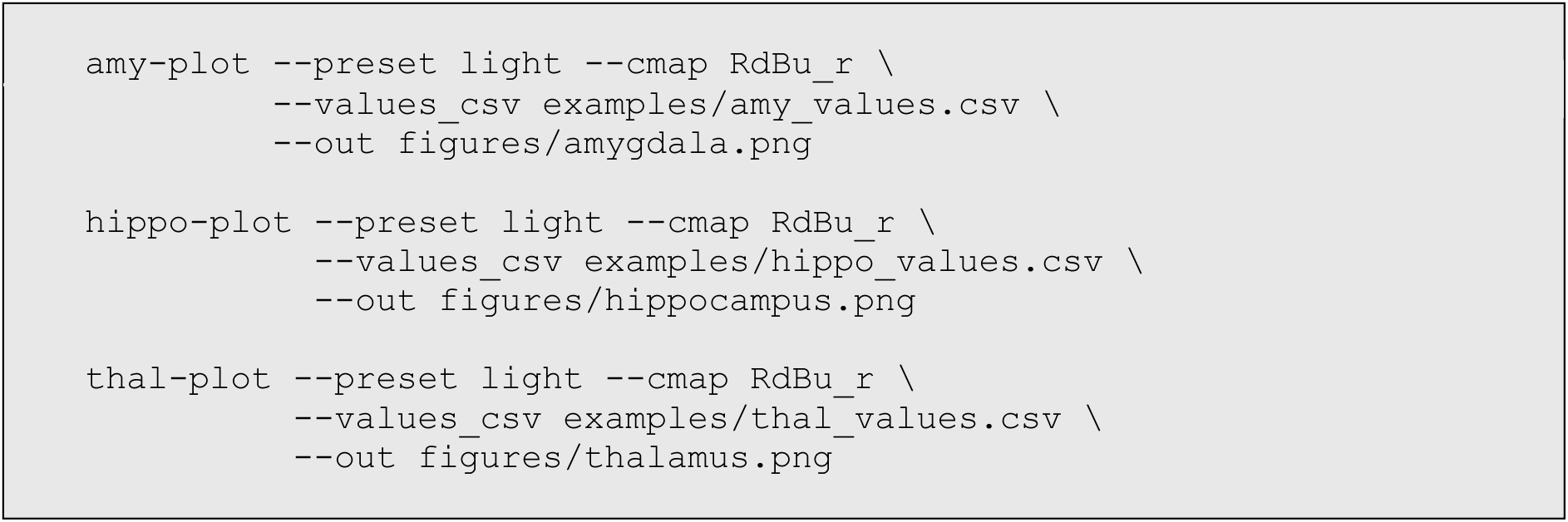

All rendering parameters are exposed through command-line flags, allowing figures to be generated reproducibly across subjects, experimental conditions, or longitudinal time points. This also enables batch processing through standard shell scripting, whereby changes to the underlying analysis or visualization parameters can be propagated across a complete set of figures without manual editing. For each structure, the left and right hemispheres are rendered side by side on a shared canvas. When input values are provided, a horizontal colorbar is included below the bilateral representation by default and can be disabled using the `--no-colorbar` option, which facilitates integration into multi-panel figures with a shared legend.

Two official rendering presets, light and dark, provide standardized visual configurations by jointly defining the background luminance, shadow parameters, edge color, and shading strength (**Figure 2**). The presets do not alter the numerical color encoding: the selected colormap and its value range are identical regardless of whether the light or dark preset is used. Instead, they determine the appearance of the anatomical base layer and inter-regional separations: white for the light preset, and black for the dark preset. Providing two alternative presets allows users to select the visual appearance that best suits their figure layout and preferred contrast, while maintaining identical numerical color encoding across both settings. Any Matplotlib colormap can be specified, allowing users to select a color scale appropriate to the type of measure being visualized. SubPlots was inspired by the ENIGMA Toolbox,^15^ which similarly supports flexible selection of visualization parameters. Because the choice of value range can affect the visual interpretation of quantitative maps, SubPlots exposes the lower and upper limits of the colormap through the `--vmin` and `--vmax` options. When specified, these values take precedence over automatic range estimation and should be kept constant when figures are compared across subjects, conditions, or panels. When neither limit is provided, SubPlots infers the range directly from the values contained in the input CSV file. The automatic procedure distinguishes between data that span both negative and positive values and data restricted to a single sign. When the input values cross zero, SubPlots defines a symmetric range according to [-M, M], M = max (|x_min_|, |x_max_|), thereby placing zero at the midpoint of the scale. This is particularly appropriate for measures such as t- or z-statistics when a diverging colormap is used. By contrast, when all input values have the same sign, the literal minimum and maximum values are used as the colormap limits. This avoids allocating a portion of the color scale to values that are absent from the data and preserves the available visual contrast.

**Figure 2.**
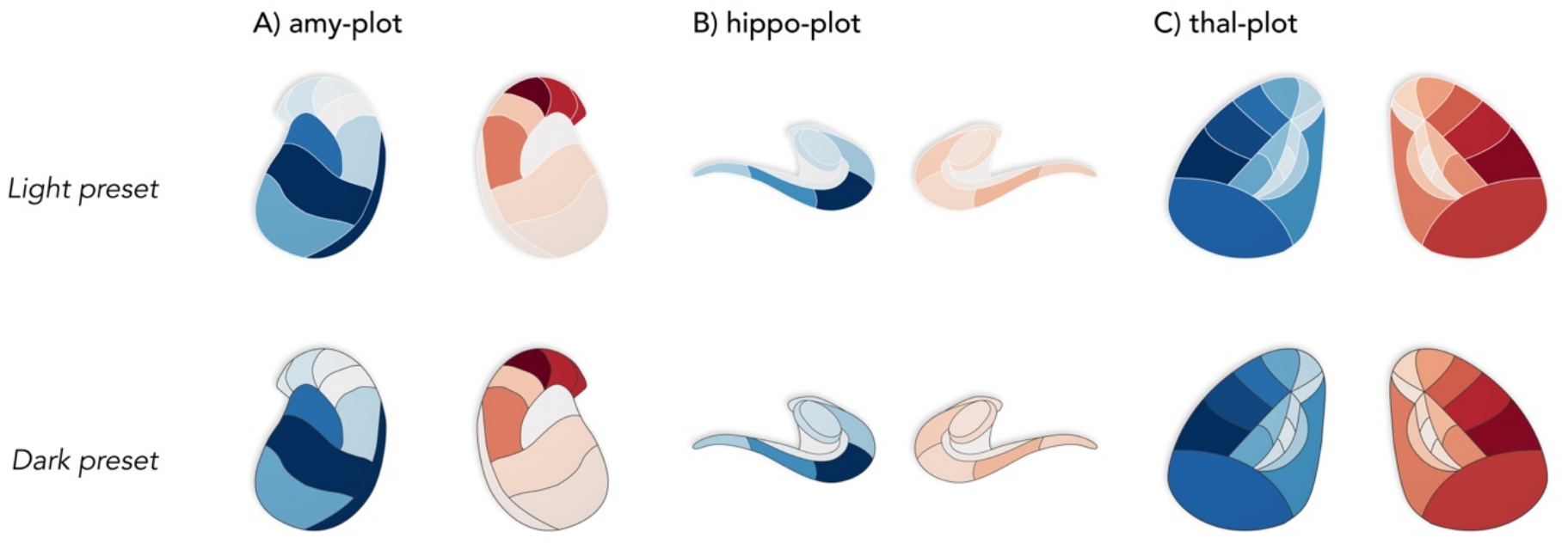
The official rendering presets. The same data rendered with the light preset (top row) and the dark preset (bottom row), for each of the three entry points: (A) amy-plot, (B) hippo-plot, and (C) thal-plot. Left and right hemispheres are displayed together on a shared canvas. The diverging colormap RdBu_r is adopted throughout, with the range fixed at ±2 and color bars suppressed for compactness.

### 2.7. The rendering pipeline

The rendering core takes two inputs: (i) an anatomical template containing the outer boundary of the structure and the closed polygon defining each substructure and (ii) a set of region-wise scalar values read from the input file. **Figure 3** illustrates the complete rendering workflow using the amygdala as an example; the same processing pipeline is applied to the hippocampal and thalamic templates.

**Figure 3.**
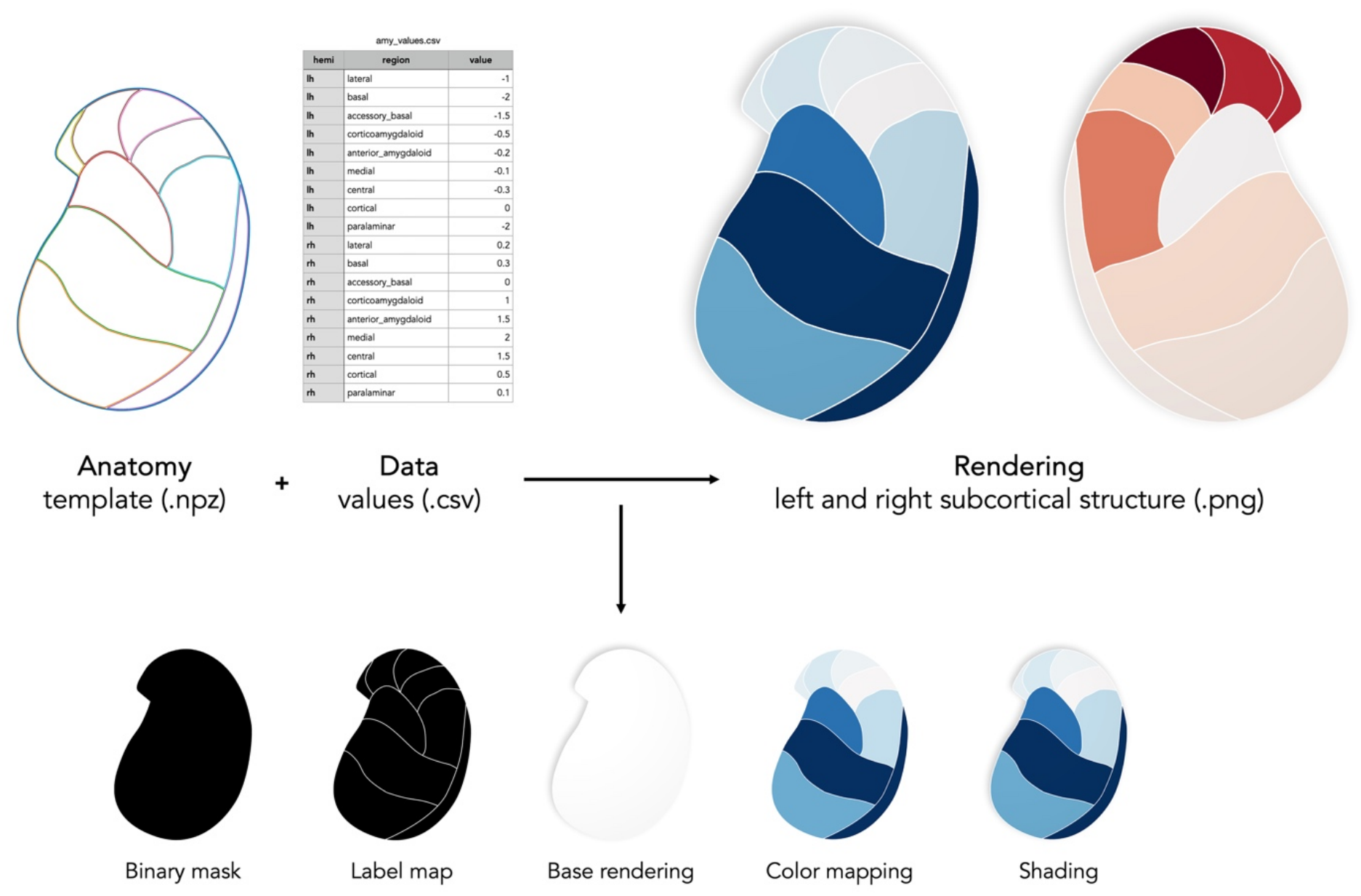
SubPlots rendering pipeline. The workflow is illustrated for the amygdala and follows the same processing sequence for the hippocampus and thalamus. A normalized polygon template (.npz) and region-wise scalar values (.csv) are combined and rasterized into an anatomical mask and subregion label map. The mask is used to generate the grayscale 2.5D base rendering and soft shadow, after which scalar values are mapped to the corresponding regions using the selected colormap. Optional shading and anatomical boundaries are then applied before the bilateral hemispheres are assembled into the final figure with a corresponding colorbar.

Because template coordinates are stored independently of image resolution, they are converted to pixels only at rendering time, allowing the same anatomical template to be rendered at different output resolutions. The coordinates are mapped onto a supersampled canvas (factor 2 in the official presets) and rasterized into a binary anatomical mask and an integer label map identifying each substructure. The label map follows the predefined template order, ensuring deterministic assignment where polygons overlap. A geometry-based two-dimensional illumination field, combining directional and radial components, is applied to a uniform grayscale base, while a blurred and offset version of the anatomical mask provides a soft shadow and the 2.5D appearance. Region-wise scalar values are then mapped to the selected colormap and applied to the corresponding labels as opaque color overlays. Regions without input values retain the underlying grayscale base. A low-strength illumination effect can optionally be applied to the colored regions, while anatomical boundaries are added as the final layer to delineate adjacent substructures. The resulting layers are alpha composited in the order shadow, anatomical base, color overlay, and boundaries and, when supersampling is enabled, downsampled to the requested output resolution using Lanczos interpolation. The left and right hemispheres are then arranged side by side on a common canvas, with a horizontal colorbar added below the bilateral representation when input values are supplied.

## 3. Template design and construction

The templates distributed with SubPlots were designed specifically for the toolbox. As original drawings, the templates are released under the Creative Commons Attribution 4.0 International License (CC BY 4.0). Because the rendering core operates on generic closed polygons rather than on structure-specific representations, the framework can in principle accommodate additional anatomical structures that can be represented as two-dimensional region outlines. This section describes how the distributed templates were created and validated; the procedure could be followed to develop templates for additional structures.

### 3.1. Drawing the anatomical schematics

Each template originated as a hand-drawn schematic realized by the first author. Rather than working from published atlas illustrations, we based the drawings directly on the corresponding segmentation output. FreeSurfer subregional segmentations were computed from T1-weighted scans and imported into 3D Slicer,^25^ where each structure was inspected interactively to determine the relative position, extent, and adjacency of its constituent regions. Initial drawings were made on paper, then imported into Adobe Photoshop and redrawn using the Pen Tool to obtain a minimal and uniform line style. Deriving the templates directly from the segmentations they are intended to represent ensured that each drawn region corresponded to a label returned by the software, that adjacency relationships reflected those present in the segmentation, and that no returned label was inadvertently omitted. The schematics were deliberately not designed as stereotaxic projections. Instead, they preserve the topological arrangement of the substructures, including which regions border one another, while simplifying contours to a level of detail that remains legible at the final figure size.

Intentional design properties were applied consistently across all the subcortical structures: (i) a single canonical view for each structure, (ii) a uniform line weight, and (iii) a comparable degree of contour simplification. This consistency allows amygdala, hippocampal, and thalamic figures to be presented side by side within the same publication without appearing to originate from different sources. The amygdala template predates the development of the toolbox. It was originally developed for earlier work from our laboratory on amygdala subnuclear volumetry and has been used to present results in previously published studies.^7– 10,26–28^ The hippocampal and thalamic templates were subsequently created using the same procedure, and all three structures were harmonized to a common visual style for inclusion in SubPlots.

### 3.2. Vectorization and validation

The drawings were exported as raster images containing black outlines only, without colored fills, and imported into Inkscape. The outlines were converted to vector paths using Trace Bitmap with a single scan and a brightness cutoff, with background removal enabled. The resulting paths were then separated using the Break Apart command, yielding one closed path for each enclosed region. Each path was assigned an identifier corresponding to the relevant region name through the XML editor, and the resulting file was saved as a plain SVG. Each region was then inspected for three properties: (i) the presence of exactly one subpath, as regions divided into multiple fragments may not fill correctly; (ii) the absence of spurious fragments, identified as subpaths smaller than a small fraction of the largest subpath for that region; and (iii) mutually consistent bounding boxes, with all regions contained within the outer boundary of the corresponding structure. Validated SVG files were subsequently converted to the packaged template format (i.e., NPZ).

## 4. Application to previously published data

To demonstrate the application of the toolbox to empirical data, we visualized subregional volumetric findings from two previously published studies on TLE. Amygdala and hippocampal findings were taken from our recent study *“Multidimensional Profiling of MRI-Negative Temporal Lobe Epilepsy Uncovers Distinct Phenotypes”*,^8^ whereas thalamic findings were taken from our previous study *“Amygdala subnuclear volumes in temporal lobe epilepsy with hippocampal sclerosis and in non-lesional patients”*.^7^ Both studies used structural MRI acquired at 3T, including 3D T1-weighted sequences used for the FreeSurfer subregional segmentations. The published group-level statistical results were compiled into CSV files and visualized using `amy-plot`, `hippo-plot`, and `thal-plot`. No new statistical analyses were performed for the present study. The figures reproduce previously reported group-level results solely to demonstrate the SubPlots visualization workflow; all underlying results are available in the corresponding manuscripts and/or supplementary materials.

**Figure 4A** illustrates the application of SubPlots to amygdala subnuclear volumetry and **Figure 4B** illustrates the application to hippocampal subfields. The figure maps the t- and p-values from the analyses reported by Ballerini et al. (2026)^8^ onto the individual amygdala nuclei and hippocampal subfields. The displayed comparisons correspond to the group-level analyses reported in the original study, including comparisons among non-lesional TLE (TLE-MRIneg), TLE with hippocampal sclerosis (TLE-HS), and healthy controls. Finally, **Figure 4C** illustrates the application of SubPlots to thalamic subregional volumetry using data from Ballerini et al. (2022).^7^ In contrast to the amygdala and hippocampal examples, the available thalamic results from this study include only the comparison between TLE-HS and healthy controls.

**Figure 4.**
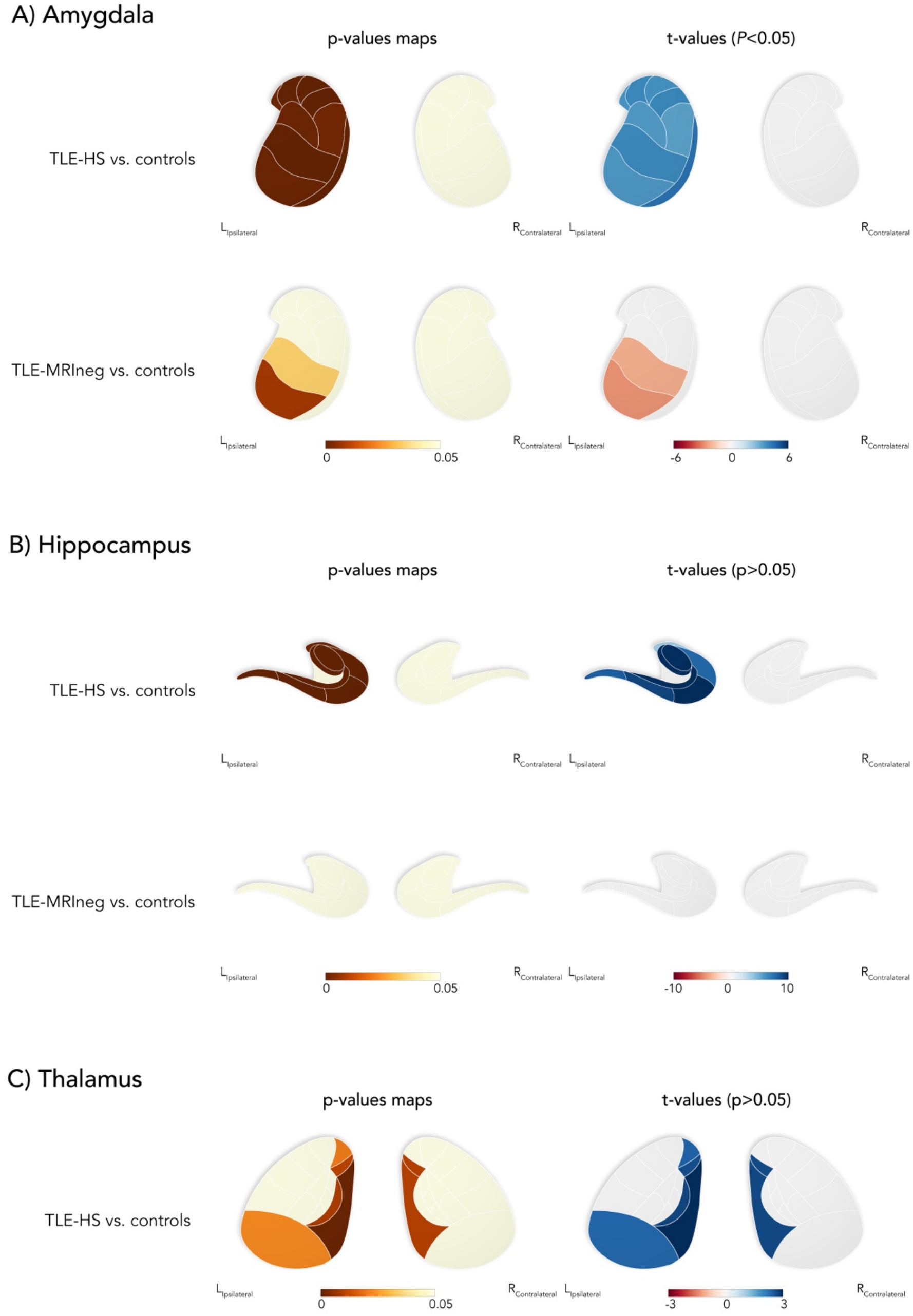
Application of SubPlots to previously published subregional volumetric findings in temporal lobe epilepsy. P-value maps (left) and corresponding thresholded t-value maps (right) are shown. For the amygdala (A) and hippocampus (B), comparisons are shown between TLE-HS and healthy controls and between TLE-MRIneg and healthy controls. For the thalamus (C), only the comparison between TLE-HS and healthy controls was available. P-values are uncorrected for multiple comparisons and displayed on a 0-0.05 scale. For visualization purposes, only t-values associated with P ≤ 0.05 are displayed, whereas t-values associated with P > 0.05 were set to zero. The color scale ranges for t-values are indicated separately for each structure. Ipsilateral and contralateral hemispheres are labelled accordingly.

For visualization purposes, uncorrected p-values were used to determine which t-values were displayed: t-values corresponding to *P* ≤ 0.05 were plotted, whereas t-values associated with *P* > 0.05 were set to zero. Mapping the published statistics onto individual nuclei preserves the anatomical organization of the original analysis and makes the regional distribution of the reported effects directly visible. Whereas numerical results are typically presented as tables or separate statistical plots, the SubPlots representation allows the reader to readily identify whether reported effects are localized to specific subnuclei or distributed across the subcortical structures.

Across the three examples, SubPlots applies the same input format and rendering conventions to anatomically distinct subcortical structures. Despite differences in the number and organization of regions, the resulting figures share a common visual language, allowing subregional results to be presented consistently across analyses. These examples also illustrate that the toolbox is not restricted to a specific statistical measure: the same framework can represent signed statistics, such as t- or z-values, as well as positive-valued measures, such as p-values or F-statistics.

## 5. Discussion

Subregional neuroimaging can reveal anatomical patterns that are obscured when complex structures are treated as single regions, yet translating these results into clear and reproducible anatomical figures remains challenging. We introduced SubPlots to address this practical gap. Although FreeSurfer^3^ provides widely used subregional segmentation modules for the amygdala,^4^ hippocampus,^5^ and thalamus,^6^ their outputs are not directly supported by a dedicated code-based visualization framework. Researchers can therefore obtain region-specific measurements, but findings are often reported in tables or visualized using generic plotting tools, manual graphical editing, or custom visualization code. These approaches may not readily convey which anatomical subregions are involved or how the observed effects are distributed within the subcortical structure under investigation. SubPlots bridges this final step by mapping region-wise statistics directly onto templates corresponding to the FreeSurfer subregional labels and generating standardized bilateral figures from simple tabular input. SubPlots is designed as the visualization step following the statistical analysis: it takes region-wise summary measures as input and maps them onto the corresponding anatomical subregions. In this respect, it complements established visualization frameworks such as ggseg^14^ and the ENIGMA Toolbox,^15^ as well as subcortex_visualization,^16^ which provides broader atlas coverage using alternative subcortical parcellations. Likewise, HippoMaps^19^ provides a surface-based representation of hippocampal anatomy through the HippUnfold pipeline,^20^ whereas SubPlots focuses on the subregional labels generated by FreeSurfer. The scope of SubPlots is therefore intentionally focused, but the same workflow can be applied across the amygdala, hippocampus, and thalamus while preserving the correspondence between each statistical result and its anatomical region.

The motivation for SubPlots arose directly from our own research experience. When we first investigated amygdala subnuclear volumetry in TLE, we could not identify a readily available tool that allowed us to represent our results in an anatomical and reproducible way. We therefore created a schematic representation of the amygdala and its nuclei, the first author drew the template manually and used it to visualize the findings of our first study.^7^ The same template was then reused across several subsequent publications.^8–10,26–28^ This approach provided a consistent way of presenting our results, but it remained a laboratory-specific and largely manual solution. With SubPlots, we have now made this workflow openly available and extended it beyond the amygdala to the hippocampus and thalamus, providing a reusable framework for visualizing subregional neuroimaging results.

### 5.1. Limitations

Several limitations of the current implementation should be considered. First, the anatomical templates are schematic representations rather than spatially accurate projections. They preserve the topological arrangement and approximate relative proportions of the subregions but do not encode stereotaxic coordinates. Therefore, distances and spatial relationships in the rendered figures should not be interpreted metrically. This limitation is consistent with the intended purpose of SubPlots, which is to visualize region-wise summary statistics and their anatomical organization rather than to provide precise spatial localization. Each structure is represented from a single fixed anatomical view, and SubPlots does not currently provide interactive control over the viewing angle as would be possible with 3D mesh-based visualization. Consequently, the appearance of some subregions reflects the selected view rather than their full 3D extent, and partially obscured regions cannot be inspected from an alternative orientation. The selected views were chosen to maximize the number of simultaneously visible subregions and are kept fixed to promote consistency across figures. Moreover, SubPlots operates at the level of discrete anatomical regions and does not support voxel-wise or vertex-wise visualization. Any spatial variation within a subregion is therefore reduced to a single regional value, which may represent a volume or another scalar measure.

The current implementation generates high-resolution raster images in PNG format. While these outputs are suitable for high-quality figure preparation, they do not retain the scalable geometric properties of vector graphics, and individual regions cannot be edited independently as vector objects in standard graphics software.

Finally, SubPlots does not perform statistical inference or validation of the supplied values. The choice of statistical measure, threshold, multiple-comparison correction, and color scale remains the responsibility of the user. Likewise, SubPlots cannot detect errors arising from the upstream segmentation. The reliability of the resulting figures therefore depends on the quality of the FreeSurfer subregional segmentation, and visual quality control of the segmented images remains necessary before measures are extracted.^29^ In addition, because the distributed templates are designed to match specific FreeSurfer subregional labels, changes in segmentation definitions or label conventions across software versions may require corresponding template updates.

### 5.2. Future directions

Several extensions could further broaden the utility of SubPlots. The framework could be expanded to additional anatomical structures by introducing new templates that follow the same polygon-based representation and rendering conventions. Of note, the FreeSurfer brainstem module^30^ was not included in the current version of SubPlots, as its subdivision into four large structures does not reach the subregional granularity targeted herein. However, finer parcellations of brainstem nuclei would represent a natural extension of the framework. Each extension would require an anatomically appropriate template and a corresponding mapping between segmentation labels and the regions represented in SubPlots, ensuring consistency with the existing framework. Community contributions could support this process, with users invited to propose additional structures through the project repository or by providing relevant anatomical references for template development. Additional viewing options could also be introduced for structures in which a single canonical view does not adequately represent all subregions.

A MATLAB interface could also be considered to make SubPlots accessible to researchers working primarily within MATLAB-based neuroimaging workflows. Additional rendering features, including region-wise opacity control, could further expand the possibilities for visualizing statistical results while retaining information about subthreshold effects. Specifically, the current rendering assigns fully opaque colors to regions with supplied values and does not support region-wise transparency. Recent recommendations have emphasized the importance of retaining subthreshold information in neuroimaging visualizations through transparent thresholding, rather than removing it entirely.^31^ Although SubPlots currently does not implement this approach, incorporating region-wise opacity control could provide an additional way to represent statistical results while preserving their anatomical context.

## 6. Conclusion

Overall, SubPlots provides a lightweight and reproducible workflow for transforming region-wise subcortical statistics into standardized anatomical figures. By supporting the subregional outputs of the FreeSurfer amygdala, hippocampal, and thalamic modules within a common visualization framework, it allows researchers to present results at the same regional level at which they were derived. Its simple tabular input, scriptable rendering, and consistent visual conventions facilitate reproducible figure generation across datasets, analyses, and studies.

## Acknowledgements

T.S. acknowledges funding from the Centre de Recherche du CHUS (CRCHUS). S.L. acknowledges support from the Molson Foundation, CRCHUS, Université de Sherbrooke, Pediatric Research Foundation, National Science and Engineering Research Council of Canada (NSERC Discovery, RGPIN-2025-06138), Fonds de recherche du Québec – Nature et Technologie (FRQNT, 378036), and the Tier-2 Canada Research Chairs Program.

## Ethics statement

This work did not involve the collection of any new human data. The demonstration in Section 4 uses previously published group-level summary statistics^7,8^. The original study was approved by the relevant ethics committee and written informed consent was obtained from all participants at that time. No additional ethical approval was required for the present work.

## Conflicts of interest

The authors declare no competing interests.

## Author contributions

A.B. developed the software and wrote the manuscript; T.S. contributed to software design and code, beta testing, and revised the manuscript; S.L. contributed to software design and code, and revised the manuscript; A.E.V. supervised the work and revised the manuscript. All authors approved the final version.

## Data and code availability

SubPlots is openly available on GitHub (https://github.com/aliceballerini/SubPlots-Toolbox) and distributed under the BSD 3-Clause License. Documentation, worked examples, and the input files used to generate all figures in this paper are provided in the repository.

## Notes

https://github.com/aliceballerini/SubPlots-Toolbox

### Competing Interest Statement

The authors have declared no competing interest.

