## Supplementary Materials for "SubPlots: A Visualization Toolbox for FreeSurfer Subregional Segmentations of the Amygdala, Hippocampus, and Thalamus"

| Region | | Subfield name | Included in SubPlots |
|---|---|---|---|
| Head | Parasubiculum | Parasubiculum | Yes as “Subiculum” |
| Head | Presubiculum-head | Presubiculum | Yes as “Subiculum” |
| Head | Subiculum-head | Subiculum | Yes as “Subiculum” |
| Head | CA1-head | CA1 | Yes as “CA1” |
| Head | CA3-head | CA2-CA3 | Yes as “CA2CA3” |
| Head | CA4-head | CA4 | Yes as “CA4” |
| Head | GC-ML-DG-head | Dentate gyrus | Yes as “DG” |
| Head | Molecular_layer_HP-head | Hippocampal molecular layer | Yes as “ML” |
| Head | HATA | Hippocampus-amygdala transition area | No |
| Body | Presubiculum-body | Presubiculum | Yes as “Subiculum” |
| Body | Subiculum-body | Subiculum | Yes as “Subiculum” |
| Body | CA1-body | CA1 | Yes as “CA1” |
| Body | CA3-body | CA2-CA3 | Yes as “CA2CA3” |
| Body | CA4-body | CA4 | Yes as “CA4” |
| Body | GC-ML-DG-body | Dentate gyrus | Yes as “DG” |
| Body | Molecular_layer_HP-body | Hippocampal molecular layer | Yes as “ML” |
| Body | Fimbria | Fimbria | Yes |
| Tail | Hippocampal_tail | Tail | Yes |
| Fissure | Hippocampa-fissure | Fissure | Yes |

**Supplementary Table 1. Correspondence between FreeSurfer hippocampal subregions and the regions represented in SubPlots.** The table lists the hippocampal subfields considered in the underlying segmentation, their region identifiers and full anatomical names, and whether they are represented in the SubPlots hippocampal template. Nuclei marked as “Yes” are represented as individual regions, whereas nuclei marked as “Yes as” are grouped into a single region used by SubPlots (i.e., subiculum, CA2, CA2CA3, DG, ML). Nuclei marked as “No” are not represented as separate regions in the current template. DG: dentate gyrus, ML: hippocampal molecular layer.

| Complex | Region | Nucleus name | Included in SubPlots |
| --- | --- | --- | --- |
| Anterior | AV | Anteroventral | Yes |
| Lateral | LD | Laterodorsal | Yes |
| | LP | Lateral posterior | Yes |
| Ventral | VA | Ventral anterior | Yes |
| | VAmc | Ventral anterior magnocellular | No |
| | VLa | Ventral lateral anterior | Yes |
| | VLp | Ventral lateral posterior | Yes |
| | VPL | Ventral posterolateral | Yes |
| | VM | Ventromedial | No |
| Intralaminar | CeM | Central medial | Yes |
| | CL | Central lateral | Yes |
| | Pc | Paracentral | No |
| | CM | Centromedian | Yes |
| | Pf | Parafascicular | Yes |
| Medial | Pt | Paratenial | No |
| | MV-re | Reuniens (medial ventral) | No |
| | MDm | Mediodorsal medial magnocellular | Yes |
| | MDl | Mediodorsal lateral parvocellular | Yes |
| Posterior | LGN | Lateral geniculate | No |
| | MGN | Medial Geniculate | No |
| | L-SG | Limitans (suprageniculate) | No |
| | PuA | Pulvinar anterior | Yes as “Pulvinar” |
| | PuM | Pulvinar medial | Yes as “Pulvinar” |
| | PuL | Pulvinar lateral | Yes as “Pulvinar” |
| | PuI | Pulvinar inferior | Yes as “Pulvinar” |
| Others | R | Reticular | No |

**Supplementary Table 2. Correspondence between FreeSurfer thalamic nuclei and the regions represented in SubPlots.** The table lists the thalamic nuclei considered in the underlying segmentation, their region identifiers and full anatomical names, and whether they are represented in the SubPlots thalamic template. Nuclei marked as “Yes” are represented as individual regions, whereas nuclei marked as “Yes as ‘Pulvinar’” are grouped into the single pulvinar region used by SubPlots. Nuclei marked as “No” are not represented as separate regions in the current template.

| hemi | region | value |
| --- | --- | --- |
| lh | lateral | -1 |
| lh | basal | -2 |
| lh | accessory_basal | -1.5 |
| lh | corticoamygdaloid | -0.5 |
| lh | anterior_amygdaloid | -0.2 |
| lh | medial | -0.1 |
| lh | central | -0.3 |
| lh | cortical | 0 |
| lh | paralaminar | -2 |
| rh | lateral | 0.2 |
| rh | basal | 0.3 |
| rh | accessory_basal | 0 |
| rh | corticoamygdaloid | 1 |
| rh | anterior_amygdaloid | 1.5 |

**Supplementary Table 3.** Example CSV input file for the amygdala. Region names must match those defined in the template; regions absent from the file are left unfilled, so partial or thresholded maps can be rendered without additional preprocessing.

| hemi | region | value |
| --- | --- | --- |
| lh | ca1 | -2 |
| lh | ca2ca3 | -0.65 |
| lh | ca4 | -0.3 |
| lh | dg | -0.4 |
| lh | ml | -0.1 |
| lh | fissure | 0 |
| lh | subiculum | -1.2 |
| lh | fimbria | -0.2 |
| lh | tail | -0.6 |
| rh | ca1 | 0.3 |
| rh | ca2ca3 | 0.45 |
| rh | ca4 | 0.2 |
| rh | dg | 0.3 |
| rh | ml | 0.1 |

**Supplementary Table 4.** Example CSV input file for the hippocampus. Region names must match those defined in the template; regions absent from the file are left unfilled, so partial or thresholded maps can be rendered without additional preprocessing.

| hemi | region | value |
| --- | --- | --- |
| lh | av | -0.5 |
| lh | va | -1 |
| lh | cem | -0.3 |
| lh | vla | -1.5 |
| lh | cm | -0.4 |
| lh | pf | -0.2 |
| lh | mdl | -0.6 |
| lh | cl | -0.3 |
| lh | ld | -0.8 |
| lh | lp | -1 |
| lh | vlp | -1.8 |
| lh | vpl | -2 |
| lh | mdm | -1.2 |
| lh | pulvinar | -1.6 |
| rh | av | 0.4 |
| rh | va | 0.8 |
| rh | cem | 0.2 |
| rh | vla | 1.2 |
| rh | cm | 0.3 |
| rh | pf | 0.1 |
| rh | mdl | 0.5 |
| rh | cl | 0.2 |
| rh | ld | 0.6 |
| rh | lp | 0.9 |

**Supplementary Table 5.** Example CSV input file for the thalamus. Region names must match those defined in the template; regions absent from the file are left unfilled, so partial or thresholded maps can be rendered without additional preprocessing.
